# Potassium binding at G:U motifs modulates RNA hairpin stability

**DOI:** 10.64898/2026.11.30.763851

**Authors:** Hala Ouzon-Shubeita, Anja Henning-Knechtel, Weiwei He, Rayan Makarem, Apollinaria Oleinikova, Serdal Kirmizialtin, Aleksander A. Rebane

**Affiliations:** Chemistry Program, Division of Science, New York University Abu Dhabi, P.O. Box 129188, Abu Dhabi, UAE; Physics Program, Division of Science, New York University Abu Dhabi, P.O. Box 129188, Abu Dhabi, UAE; Department of Chemistry, New York University (NYU), New York, New York 10003, USA

## Abstract

RNA stability is critically dependent on the ionic environment, yet the sequence-dependent rules governing ion effects remain to be discovered. Here, we combined single-molecule optical tweezers with all-atom molecular dynamics simulations to study a G:U-rich hairpin derived from the long noncoding RNA MALAT1. Optical tweezers experiments revealed that potassium stabilizes this hairpin more effectively than sodium, thereby inverting the conventional hierarchy of monovalent-ion effects observed for similar folds. Simulations showed that this enhanced stability arises from preferential localization of K^+^ near G:U wobble-rich regions. The addition of magnesium further increased hairpin stability in both Na^+^ and K^+^ environments, reversing the relative stability from K^+^ to Na^+^ in Mg^2+^/monovalent mixtures due to ion competition effects. Our findings reveal a nuanced view of monovalent-induced RNA stabilization that not only depends on charge density but also on sequence effects. Given the prominence of G:U rich regions in RNA structures, this finding has broad implications for the structural stability of RNAs.

## 1 Introduction

Among monovalent cations, K^+^ and Na^+^ are particularly abundant in biological environments. In mammalian cells, K^+^ is the predominant intracellular cation, with typical concentrations of 140–150 mM (1) compared to Na^+^ concentrations of 5–15 mM (2). By contrast, Na^+^ predominates in extracellular fluid, with physiological plasma concentrations of approximately 135–145 mM (3). Magnesium is the most abundant intracellular divalent cation, with typical concentrations of free Mg^2+^ ranging 0.5–1 mM in the cytosol (4) and approximately 0.7–1.0 mM in the extracellular fluid (5). These different ionic compositions imply distinct functional roles in cellular processes.

One such role is RNA folding and stability. Highly charged RNA backbones depend strongly on these cations for folding. Cations condense around the negatively charged phosphate backbone to screen electrostatic repulsion between phosphate groups (6, 7). The extent and mode of this stabilization depend on cation valence and size. As a general principle, the divalent cation Mg^2+^ interacts more strongly and specifically with RNA tertiary motifs, whereas monovalent ions (K^+^/Na^+^) are often treated as charge screeners that nonspecifically condense around RNA to neutralize excess negative charge. As a result, many theoretical studies and coarse-grained simulations treat the effects of monovalent ions using the Debye–Hückel approximation, often neglecting ion-specific charge-density effects for monovalent cations (8, 9)

However, cation effects are not determined by phosphate screening alone. RNA grooves, tertiary folds, and noncanonical base pairs can create local electrostatic environments that favor particular ions (10). Such local cation-binding sites are well established in folded RNAs (11–13). Early crystallographic studies of yeast tRNA_Phe_, for example, identified at least four site-specifically bound Mg^2+^ ions (14). In the hammerhead ribozyme, discrete Na^+^ sites have been resolved in the catalytic core; several Mg^2+^-binding sites have also been identified within the same ribozyme fold (15, 16). Another important example is the Loop E domain of *E. coli* 5S rRNA, where four metal ions form a “metal-ion zipper” that stabilizes a region rich in noncanonical base pairs (17).

Monovalent-ion coordination is also a defining feature of the well known RNA G-quadruplexes, in which K^+^ ions occupy the central channel between stacked G-quartets and are coordinated by guanine O6 atoms (18, 19). Together, these examples illustrate how specific RNA structural motifs, including regions rich in noncanonical base pairs, can create local environments for cation coordination.

Among these noncanonical motifs, G:U wobble pairs are particularly widespread. They are the most common non-Watson–Crick base pairs in RNA and occur in rRNAs, coding transcripts, and lncRNAs (20, 21). G:U mismatches introduce local structural distortions while maintaining an overall A-form geometry, with guanine N7 and O6 and uridine O4 exposed toward the major groove, thereby creating a negatively charged interaction region that can favor cation localization (22). Electrostatic calculations estimate that this arrangement generates an enhanced negative electrostatic potential in the major groove, suggesting that G:U-rich motifs promote local cation accumulation (23, 24). Although K^+^ ions have been observed near G:U-containing tertiary motifs, for example beneath the AA-platform in the Tetrahymena group I intron P4-P6 domain (25), it remains unresolved whether G:U-rich RNA secondary structures exhibit preferential K^+^ binding and how this affects the stability of RNA secondary structure. Most established examples of ion-specific stabilization involve tertiary motifs or large RNA assemblies. Whether local motifs within RNA secondary structures encode distinct monovalent-cation preferences remains less clear. Here, we combine single-molecule optical tweezers (OT) with all-atom molecular dynamics simulations to study a G:U-rich hairpin derived from MALAT1, an abundant nuclear lncRNA involved in gene regulation and alternative splicing (26). OT measurements reveal that under monovalent-only conditions, K^+^ stabilizes the hairpin more strongly than Na^+^, reversing the preference reported in earlier studies (27–29). Replacing G:U with G:C pairs in the same construct reverses this preference. Simulations show this stability correlates with the preferential K^+^ association with major-groove sites near G:U pairs. At comparable ionic strength, mechanical stability is greatest in Mg^2+^-only buffer and higher in Na^+^/Mg^2+^ than in K^+^/Mg^2+^ mixtures. Mixed-ion simulations suggest competition at backbone and major-groove sites that may weaken electrostatic screening. Together, these results show that the affinity of G:U wobble pairs to K^+^ and competition between monovalent and divalent cations are important factors that influence RNA stability. As cellular medium is a mixture of mono- and divalent ions and G:U wobble pairs are abundant in RNA structural units our results have implications in RNA structure and dynamics.

## 2 MATERIALS AND METHODS

### 2.1 RNA hairpin construct design

An RNA oligonucleotide corresponding to nucleotides 2561-2581 of the human MALAT1 transcript (RefSeq: NR_002819) was synthesized by GenScript Biotech. The sequence of the oligo is as follows: 5’-/Phos/CAUUGCGCAUUGCGUUUUCGGCUCUGGUUU UUCAAUGUUUUUGCAUUGGACUUUGAAGGACUAGG GCCGUUUGGUAUAGCAUUCUAG-3’.

The underlined portion of the sequence was used for ligation to functionalized DNA handles using the short handles Hairpin Labeling and Tethering Kit (LUMICKS, Netherlands), in preparation for single-molecule pulling experiments experiments (Fig. 1C). A control hairpin in which all G:U/U:G base pairs were replaced with G:C/C:G base pairs (designated as G:U-free) was synthesized by GenScript Biotech and ligated to DNA handles as described above.

**Figure 1.**
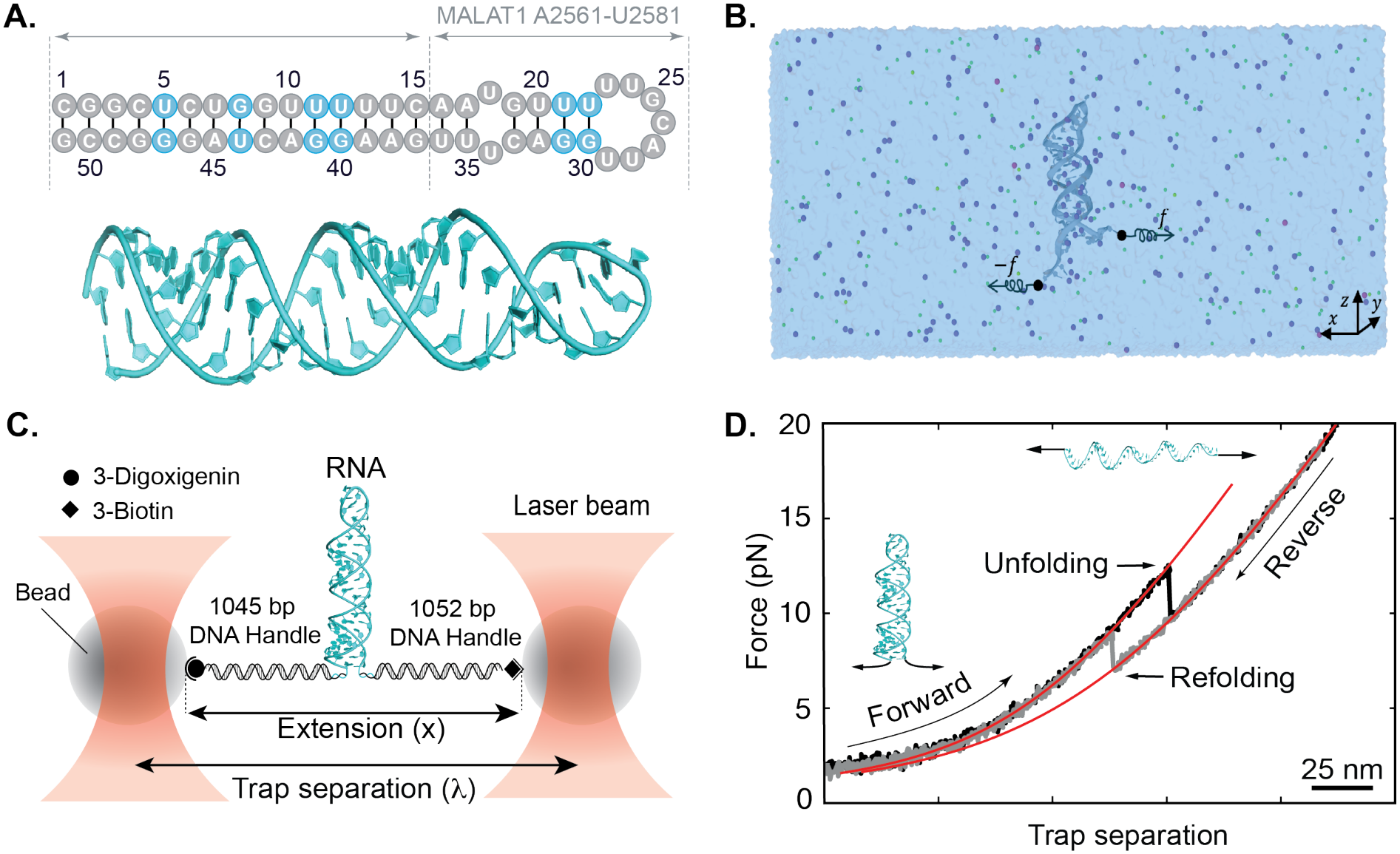
RNA hairpin sequence and experimental setup. **(A)** Secondary structure of the 51-nucleotide MALAT1-like RNA hairpin. **(B)** Setup for the steered MD simulations, designed to mimic an optical-tweezers experiment. The RNA hairpin (*gray*) is oriented approximately perpendicular to the pulling direction and pulled by the terminal nucleotides by imposing a gradually increasing trap separation at 10 nm/s. Counterions are shown as colored spheres. **(C)** Single-molecule optical tweezers showing the RNA hairpin tethered between two optically trapped beads via two 1 kbp double-stranded DNA handles. The left handle is functionalized with three digoxigenin moieties that bind to an anti-digoxigenin-coated bead, and the right handle is functionalized with three biotin moieties and binds a streptavidin-coated bead. The tether is stretched or relaxed by moving the traps while recording the tether extension and force on the tether at submillisecond resolution. **(D)** Typical force–trap separation curves (FTCs) obtained at showing unfolding (forward, *black*) and refolding (reverse, *gray*) paths. Arrows mark unfolding and refolding events. The red curve indicates a fit with the worm-like chain model (WLC).

### 2.2 Single-Molecule Optical Tweezers Experiments

Single-molecule experiments were conducted at room temperature using a C-Trap Dymo700 (LUMICKS, Netherlands). Measurements were performed on different days using freshly prepared buffers for each experimental session. A five-channel microfluidic flow cell was employed, with three channels utilized for during experiment. Before loading the hairpin/DNA handles in channel 1, the construct was incubated with 0.81 µm anti-digoxigenin (anti-dig)–coated beads (Spherotech DIGP-08-2. 0.1 % w/v) for 15 minutes. To initiate the assay, one anti-dig–coated bead was trapped in channel 1 using optical trap 2. The microstage was then finely adjusted to position trap 1 at the interface of the orthogonal channel 4, enabling the capture of a single 1.18 um streptavidin-coated bead (Spherotech SVP-10-5, 1 % w/v) without dislodging the anti-dig bead. Once both beads were secured, the traps were rapidly transferred to channel 3, which contained the measurement buffer supplemented with an oxygen scavenging system and 2 mM Trolox. Tethering of individual RNA hairpins was performed in channel 3. Trap 1 was held stationary while trap 2 was moved laterally toward and away from trap 1, maintaining alignment in the horizontal plane. A successful tethering event was indicated by a sudden increase in force when moving the bead away from trap 1. Force–extension curves were subsequently acquired at a constant pulling speed of 10 nm/s. Bead displacements from their respective trap centers were collected at a sampling frequency of 78.125 kHz using back-focal plane interferometry. The trap stiffness was acquired for each trap before every experiment using power spectrum analysis of untethered beads, with variation of no more than 6 % between beads (30). The force was then calculated from the bead displacements using Hooke’s law. The trap-to-trap distance (trap separation) was computed from the high-frequency position data of mirror 1 and the displacement of the beads from their traps. About 8 molecules (separate pairs of beads) were collected per condition yielding an average of approximately 240 cycles per condition.

### 2.3 RNA Hairpin Folding and Unfolding Under Varied Ionic Conditions

Experiments were conducted using Tris buffer (Sigma-Aldrich T15760, ≥ 99.0 %) prepared in its acid form and adjusted to the desired pH using appropriate hydroxides of monovalent cations. In the conditions with no Na^+^/K^+^ ions, a mixture of Tris acid and base was utilized to achieve a pH of 8, which was then titrated to pH 7.5 using HCl. Buffer Composition were as follows: **Na**^**+**^ **Buffer**: 40 mM Tris (pH 7.5), 100 mM NaCl, 0.5 mM EDTA. **K**^**+**^ **Buffer**: 40 mM Tris (pH 7.5), 100 mM KCl, 0.5 mM EDTA. **Na**^**+**^**+Mg**^**2+**^ **Buffer**: 40 mM Tris (pH 7.5), 100 mM NaCl, 2 mM MgCl_2_. **K**^**+**^**+Mg**^**2+**^ **Buffer**: 40 mM Tris (pH 7.5), 100 mM KCl, 2 mM MgCl_2_. And **Mg**^**2+**^**-only Buffer**: 40 mM Tris (pH 7.5), 35 mM MgCl_2_. To prevent RNA degradation, 1.6 U/mL of RNase inhibitor (RiboLock RNase Inhibitor, Thermo Fisher Scientific EO0381) was incorporated into all buffers. Additionally, an oxygen scavenging system (OSS) of 1.2 mg/ml Glucose (Merch G5767), 0.04 mg/ml Glucose Oxidase (Merck G7141-10KU) and 0.008 mg/ml Catalase (Merch C30-1g) was employed (31), supplemented with 2 mM Trolox (Thermo Scientific 218940010).

### 2.4 Optical tweezers data analysis

The raw time series of trap separation, *λ*_raw_(*t*), tether extension *x*(*t*), and force of the moved trap, *f*_raw_(*t*), (32) were downsampled to 500 Hz and separated into pulling and relaxation branches. The beginning and end of each unfolding and refolding rip were identified using an automated script. The unfolding and refolding forces, *f*_U_ and *f*_F_, and the unfolding and refolding extensions, *x*_U_ and *x*_F_, were defined as the force at the beginning of the corresponding rip, with then Δ*x* = *x*_*U*_ − *x*_*F*_ being the tether extension change accompanying the unfolding transition. Transition-force means and sample standard deviations (SDs) were calculated from the pooled accepted cycles for each condition. The standard error of the mean (SEM) reported in the text was calculated as 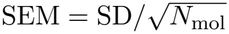, where *N*_mol_ is the number of molecules rather than the number of cycles. Cycle counts were reported separately.

Force vs. trap-separation curves (FTCs) were aligned, first among cycles within a molecule, and then across molecules using trap–separation offsets,

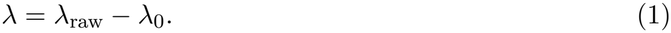

These offsets did not alter the unfolding or refolding work values used in the subsequent free-energy analysis, but allowed common limits to be applied to all work integrals when comparing conditions.

Next, a representative pulling–relaxation cycle from each molecule was used to simultaneously fit the folded and unfolded branches using the bead displacements, the extensible worm-like chain model (WLC) for each of the elastic components (double-stranded DNA handles, DNA–RNA hybrid, unfolded single-stranded RNA) and the one-segment freely-jointed chain model (FJC) with Kuhn length *d*_rod_ = 2 nm for the folded RNA hairpin (28, 33, 34). The force–extension and force–trap-separation were therefore defined as

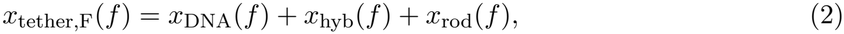

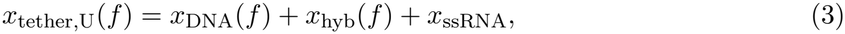

and

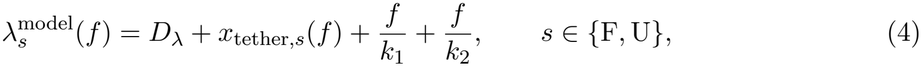

where *D*_*λ*_ is a fitting parameter that corrects for variations in bead sizes and

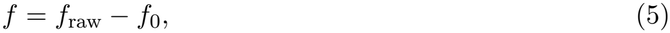

is the force corrected with fitting parameter *f*_0_. Using the corrected force, *f*, in the displacement terms in Eq. 4 is equivalent to having an additional contribution to *D*_*λ*_ (or *λ*_0_) and therefore does not impact the free energy analysis below.

For each WLC element *j*, the extensible Bouchiat worm-like-chain model was written as (35)

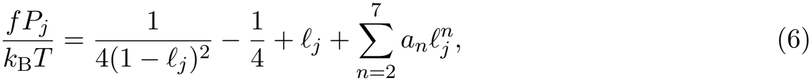

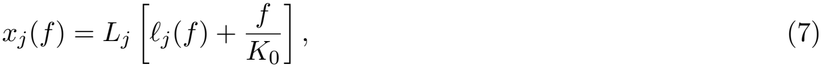

where *L*_*j*_ and *P*_*j*_ are the contour and persistence lengths, respectively, *K*_0_ is the stretch modulus, and *l*_*j*_ is obtained by numerically inverting the first equation. The Bouchiat coefficients are

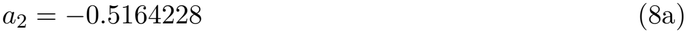

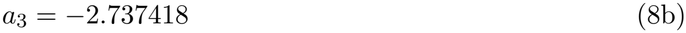

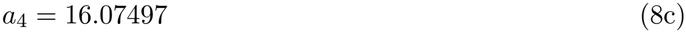

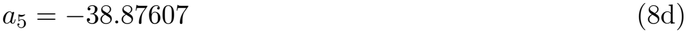

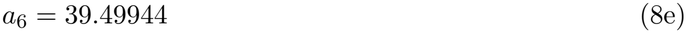

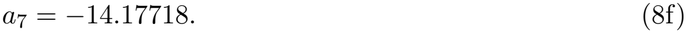

The folded RNA stem was represented as a freely orienting rigid segment using the Langevin function (28),

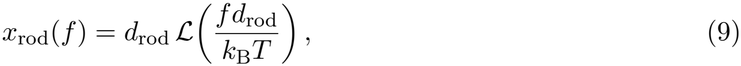

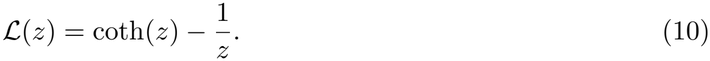

The contour lengths were fixed during fitting using *L*_*c*_ = *n × d*, with *n*_DNA_ = 2097 bp and *d*_DNA_ = 0.34 nm bp^−1^ for the dsDNA handles (34), *n*_hybrid_ = 36 bp and *d*_hybrid_ = 0.27 nm bp^−1^ for the DNA–RNA hybrid (11), and *n*_RNA_ = 57 nt and *d*_RNA_ = 0.665 nm nt^−1^ for the unfolded ssRNA and linker (11). Thus,

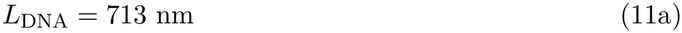

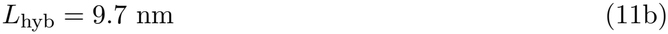

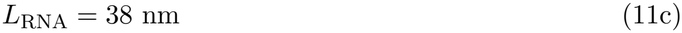

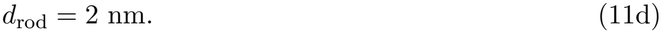

The persistence lengths, stretch modulus, *d*_*λ*_, *x*_0_, and *f*_0_ were fitted, while the calibrated trap stiffnesses *k*_1_ and *k*_2_ were held fixed(30). The model reproduced observed FTCs for *P*_DNA_ = 40 nm, *P*_hyb_ = 12 nm, *P*_ssRNA_ = 0.6 nm, and *K*_0_ = 600 pN, however, we allowed variation of these parameters during fitting to improve accuracy of the computed *W*_stretch_.

The measured forward and reverse work values were calculated by trapezoidal integration of force with respect to trap separation:

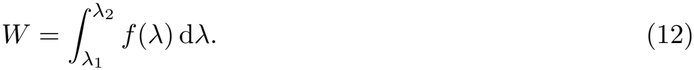

Relaxation traces were reversed before work calculation so that both branches followed the same increasing trap-separation convention. The resulting relaxation integral therefore represented the sign-mirrored reverse work, −*W*_R_. The measured work was corrected by subtracting the net elastic stretching contribution, *W*_stretch_, of the optical traps, DNA handles, DNA–RNA hybrid, and RNA in the appropriate folded or unfolded state. For each molecule, the fitted elastic relation 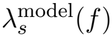, with *s* ∈ *{*F, U*}* (Eq. 4), was numerically inverted and the fitted-force areas were evaluated as

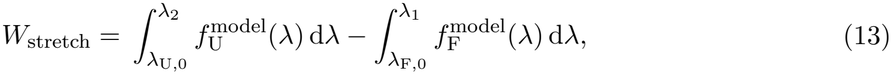

where *λ*_*s*,0_ denotes the model trap separation at zero physical force, *f*_raw_. Work was expressed in units of *k*_B_*T*, using *k*_B_*T* = 4.114 pN nm.

For each condition, the corrected unfolding works, *W*_F_ (forward), and mirrored refolding works, −*W*_R_ (reverse), were pooled and histogrammed using common equal-width bins spanning their combined range. The normalized histograms provided estimates of *P*_F_(*W* ) and *P*_R_(−*W* ), following previous optical-tweezers analyses of RNA folding (11, 36). Applied to the forward and reverse protocols, the Jarzynski equality and Jensen’s inequality give the bounds (37)

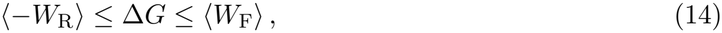

where Δ*G* = *G*_U_ − *G*_F_ is the Gibbs free energy of unfolding at equilibrium and at zero force. The Crooks fluctuation theorem further predicts (38)

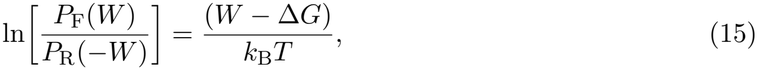

so the two work distributions intersect at *W* = Δ*G*.

Because estimates based directly on the histogram crossing or log-ratio intercept depend on binning, Δ*G* was estimated from the unbinned forward and mirrored-reverse work values using the Bennett acceptance-ratio method (39, 40). The histogram-based log ratio was retained as a consistency test of the Crooks relation. Only bins containing observations from both directions were included, and ln[*P*_F_(*W* )*/P*_R_(−*W* )] was fitted as a function of *W* − Δ*G*. With work expressed in units of *k*_B_*T*, the Crooks relation predicts a slope of one.

Uncertainty in Δ*G* and the histogram-based log-ratio slope was estimated from 1000 nonparametric bootstrap replicates, with the forward and mirrored-reverse work values resampled independently with replacement. For each replicate, Δ*G* was recalculated using the Bennett acceptance-ratio method, and the log-ratio slope was refitted. The bootstrap standard error (SE) was calculated as the sample SD of the finite bootstrap estimates. For differences between conditions, the SE of ΔΔ*G* = Δ*G*_1_ − Δ*G*_2_ was propagated in quadrature as 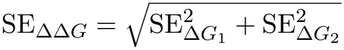. The resulting 95% percentile confidence intervals are shown as shaded bands in Fig. 2C and D.

**Figure 2.**
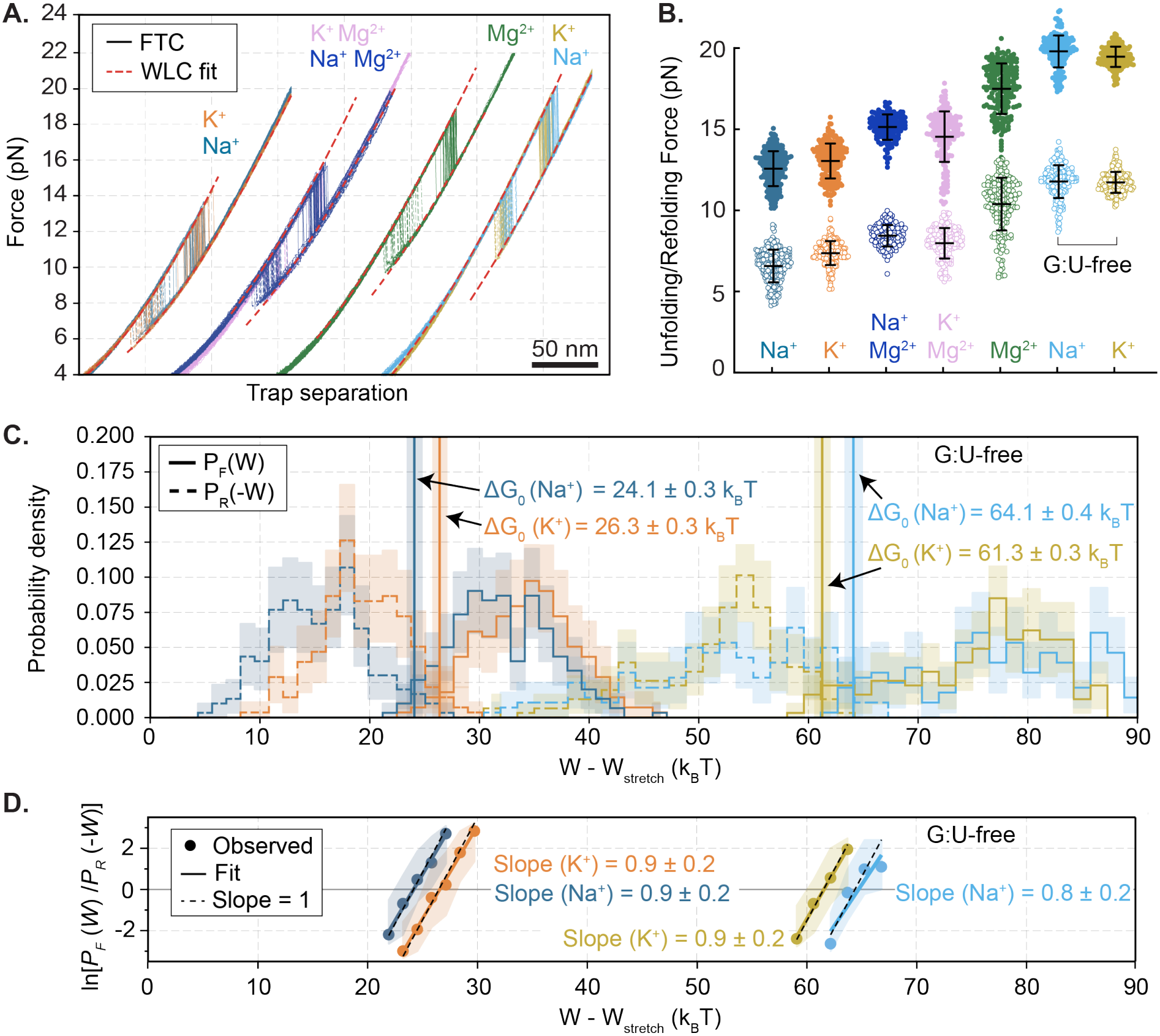
Optical tweezers measurements of cation-dependent mechanical stability of the MALAT1-like RNA hairpin. **(A)** Representative FTCs stemming from one molecule per ionic condition. Higher unfolding and folding forces indicate higher mechanical stability of the MALAT1-like hairpin. Red dashed curves are fits with elastic model of traps, handles and RNA. **(B)** Unfolding forces (*closed circles*) and refolding forces (*open circles*) collected from different molecules and cycles. Each dot represents one unfolding/folding event. Error bars represent the standard deviation (SD). **(C)** Forward unfolding (*P*_F_(*W* ); *solid*) and reverse folding (*P*_R_(−*W* ); *dashed*) work distributions corrected for stretching contributions. Vertical lines indicate the equilibrium Gibbs free energy of unfolding at zero force, Δ*G*, obtained from the Bennett acceptance-ratio method. **(D)** Crooks fluctuation-theorem (CFT) consistency test showing ln[*P*_F_(*W* )*/P*_R_(−*W* )] (*symbols*) for overlapping bins of the forward and reverse work distributions, linear fits (*solid lines*), and the Crooks prediction with unit slope (*dashed lines*). Ionic conditions: 100 mM Na^+^ (*blue*), 100 mM K^+^ (*orange*), 100 mM Na^+^ and 2 mM Mg^2+^ (*deep blue*), 100 mM K^+^ and 2 mM Mg^2+^ (*pink*), 35 mM Mg^2+^ (*green*), G:U-free hairpin in 100 mM K^+^ (*hazel*) and G:U-free hairpin in 100 mM Na^+^ (*light blue*). Shaded bands in (C) and (D) indicate 95% confidence intervals determined by bootstrapping.

### 2.5 Molecular Dynamics Simulations

All-atom molecular dynamics (MD) simulations were carried out to elucidate the atomic-level mechanisms underlying the ion-dependent stability differences of a MALAT-like RNA hairpin observed in our experiments. Simulations were carried out using the GROMACS 2018.8 package (41), employing the HBCUFIX force field (42) and the TIP3P water model (43). Force field parameters for the ions were adopted as follows: Mg^2+^ ions were described using the Allnér-Nilsson-Villa parameters (44), K^+^ ions with Dang parameters (45), and Na^+^ ions with Joung-Cheatham parameters (46).

### 2.6 Preparation of the Simulation Box

An initial structural model of the MALAT-like RNA hairpin was generated using AlphaFold (47). Five simulation systems, each representing a distinct experimental ionic environment, were build by centering the RNA within a triclinic simulation box and solvating it with explicit TIP3P water molecules. Ion concentrations were set to reflect experimental conditions: 100 mM Na^+^ or K^+^ for monovalent ion systems; 2 mM Mg^2+^ in mixed-ion systems with Na^+^ or K^+^; and 35 mM Mg^2+^ for Mg^2+^-only systems. Chloride (Cl^-^) ions were added to neutralize the overall charge.

Each system underwent energy minimization to remove steric clashes and refine atomic positions. This was followed by a three-step equilibration protocol: (1) a 1 ns NPT simulation at 300 K and 1 bar to stabilize the box volume, (2) a 1 ns NVT simulation at 300 K to equilibrate the solvent and ions, and (3) a 100 ns NPT simulation at 300 K and 1 bar to further equilibrate the distribution of ions and water molecules around the RNA. During all equilibration phases, RNA solute atoms were restrained to their initial positions using a harmonic potential with a force constant of 1000 kJ mol^-1^ nm^-2^. The starting structure for each phase was taken from the final frame of the preceding step. After equilibration, all positional restraints were removed, and each system was subjected to a 500 ns production MD simulation under NPT conditions at 300 K and 1 bar. Coordinates and energies were saved every 1 ps for analysis.

### 2.7 General MD Simulation Parameters

Energy minimizations were performed using the steepest descent algorithm. Periodic boundary conditions were applied in all three spatial dimensions for NVT and NPT simulations. Long-range electrostatic interactions were treated with the Particle Mesh Ewald (PME) method (48, 49), using a real-space cutoff of 1.0 nm, Fourier grid spacing of 0.16 nm, and cubic interpolation. A cutoff of 1.0 nm was applied to van der Waals interactions, and long-range dispersion correction were included for both energy and pressure.

Covalent bonds involving hydrogen atoms in the RNA were constrained using the LINCS algorithm (50), while water molecule geometries were constrained using the SETTLE algorithm (51). The equations of motion were integrated using the leap-frog algorithm with a time step of 1 fs.

Temperature was maintained at 300 K using the velocity-rescaling thermostat (V-rescale) (52). Pressure was controlled at 1 bar using the Parrinello–Rahman barostat (53) for all NPT simulations.

### 2.8 Steered MD Simulations

To characterize the mechanical unfolding of the MALAT-like RNA hairpin, we carried out steered molecular dynamics (SMD) simulations under salt conditions corresponding to those used experimentally (54). The protocol was designed to mimic an optical-tweezers experiment by gradually increasing the molecular extension and recording the resulting restoring force.

The pulling coordinate was defined as the end-to-end extension of the RNA, calculated as the distance between the centers of two terminal residues (1C and 51G). A time-dependent harmonic moving restraint was then applied along this extension coordinate. The system was first held at its initial extension of ∼1.0 nm for 10 ns to stabilize the starting state. The target extension was subsequently increased from 1.0 to 31.0 nm over the next 300ns at fixed rate, followed by an additional holding stage at 31.0 nm for 10ns. The associated PLUMED input file has been made available through PLUMED-NEST (55). This slow pulling protocol enabled gradual mechanical unfolding of the RNA and allowed us to characterize its resistance to extension under near-equilibrium conditions.

The instantaneous extension and the corresponding force were recorded every 10 steps. The resulting force-extension curves were used to quantify the mechanical response of the RNA during unfolding.

### 2.9 Analysis of Molecular Dynamics Simulations

For analysis of the equilibrium simulations, the final 400 ns of each production trajectory were used. In each frame, the RNA molecule was re-centered within the simulation box to ensure consistent spatial positioning and integrity.

To quantify ion accumulation and the resulting net charge distribution around RNA, the excess number of ions was computed in a defined region surrounding the RNA by comparing local ion densities to those in the bulk solution. All analyses were performed using the MDAnalysis library (56, 57).

For each frame of the molecular dynamics trajectory, the radial distances of all ions from the RNA center of mass were calculated. The RNA region was defined as a spherical shell with a radius of *r*_shell_ = 45 Å centered on the RNA. The bulk ion concentration was estimated using a concentric spherical shell extending from *r*_shell_ = 45 Å to *r*_bulk_ = 50 Å.

#### Quantification of bound Ions

The spatial distribution of ions around the RNA was quantified using the radial distribution function (RDF), *g*_*X*−*Y*_ (*r*), which describes the probability of finding ions of type *X* at a distance *r* from the surface atoms of the RNA (*S*) relative to a uniform distribution.

To analyze ion distribution with respect to specific RNA features, the RNA surface was partitioned into three regions: the phosphate backbone, the major groove, and the minor groove. The phosphate group was defined based on the nucleobase atoms by OP1, OP2. The major groove was represented by N7, O6, N6, N4, and O4, and the minor groove was defined by N3, N2, and O2 atoms of the RNA.

The cumulative number of ions of type *X* around a specific RNA surface region *S* up to a distance *R, N*_*X*−*S*_(*R*), was calculated by integrating the RDF:

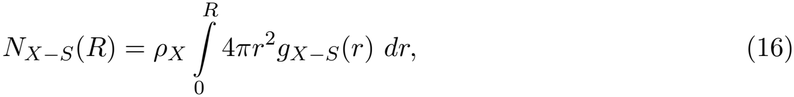

where *ρ*_*X*_ = *N*_*X*_*/V* is the bulk number density of ions of type *X* in the simulation box.

The excess number of ions of type *X* (Δ*N*_*X*_ ) in the RNA region was determined by subtracting the expected number of ions, based on the scaled bulk concentration, from the observed average number of ions in the RNA shell:

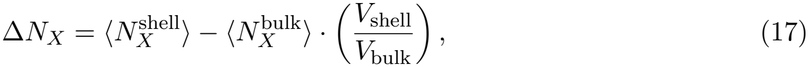

where 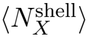 and 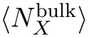 represent the time-averaged numbers of ions of species *X* within the RNA shell and the bulk shell, respectively, and *V*_shell_ and *V*_bulk_ are the corresponding shell volumes. The net excess charge in the RNA region (*Q*_excess_) was then calculated by summing the excess ion numbers, weighted by their valencies *z*_*X*_:

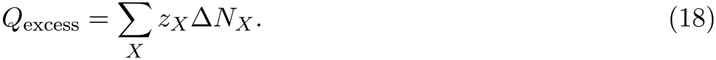

This is used to compute the screening percentage given the bare charge of the RNA, *Q*_*RNA*_, using

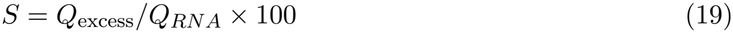

All reported quantities in this section were averaged over the entire simulation trajectory, and standard deviations were computed to quantify uncertainties.

#### Local charge concentration and screening

To assess the local concentration of cations around individual RNA base pairs, the approach outlined by Nguyen *et al*. (58) was followed. For a given base pair *i*, the local concentration of each cation species was calculated as:

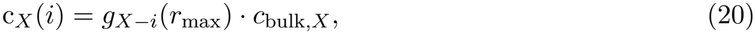

where *g*_*X*−*i*_(*r*_max_) represents the maximum value of the radial distribution function (RDF) between the cation species *X* and a selected atomic group of RNA residues *i* (comprising all nitrogen and oxygen atoms), and *c*_bulk,*X*_ is the bulk concentration of ion species *X*.

The local charge *q*_*i*_ associated with each RNA base pair was then determined by summing the contributions of all cation species. This was achieved by multiplying the local concentration of each cation species around base pair *i* by its valency *z*_*X*_:

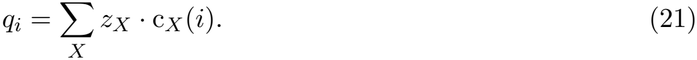

Similarly, the local charge associated with the major groove of each residue was evaluated by restricting the calculation to specific nitrogen and oxygen atoms (A: N6 and N7; G: O6 and N7; C: O2 and N4; U: O4). For each RNA residue *i*, the local charge *q*_*i*_ was determined as described above, and the results were subsequently averaged over each residue type (G, C, A, and U).

#### Visualization of data

Typical association patterns of K^+^ ions with G:U base pairs were examined using Visual Molecular Dynamics (VMD) version 1.9.3 (59). Representative simulation frames were selected and visualized to illustrate the preferred binding sites and interaction geometries of K^+^ ions around the G:U wobble pairs.

## 3 RESULTS

### 3.1 Single-Molecule Measurements of MALAT1-like RNA Stability

To determine the effect of solvent conditions on the mechanical stability of G:U-rich RNA, we synthesized an RNA construct based on hairpin H64 (nts 2556–2586) in the MALAT1 transcript and ligated it to two ∼1 kbp DNA handles for single-molecule pulling with optical tweezers (Fig. 1A). The MALAT1-like hairpin contains six G:U wobble pairs within its 22-base-pair stem (Fig. 1A, *blue*). In native MALAT1, adenosine N^6^-methylation induces a structural switch that increases the accessibility of a uridine-rich motif recognized by the splicing regulator hnRNPC (60–62). We tethered the construct between two optically trapped polystyrene beads and performed pulling experiments in buffers that varied in cation composition but had comparable ionic strengths (*I* = 101–137 mM) based on the added salts (Fig. 1C). During each pulling cycle, we increased and decreased the trap separation at a constant speed of 10 nm/s to stretch and relax the tether, respectively, while recording force on the tether. The resulting force-trap separation curves (FTCs) report the mechanical response of the complete tether and resolve hairpin unfolding and refolding as abrupt force rips (Fig. 1D).

The hairpin was at folded at the start of the representative cycle shown in Fig. 1D. Increasing the trap separation along the stretching branch (*black*) unfolded the hairpin in a single cooperative transition, observed as a sudden decrease in force. On the subsequent relaxation branch (*gray*), the hairpin refolded in a single transition at a lower force, observed as a sudden increase in force. We defined the unfolding and folding forces, *f*_U_ and *f*_F_, as the forces measured at the onset of the corresponding rips. At a fixed pulling speed, higher transition forces indicate greater mechanical stability. The hysteresis between *f*_U_ and *f*_F_ reflects barrier-limited kinetics under finite-rate, nonequilibrium pulling. Repeated cycles on the same tether can yield different unfolding and folding forces even when the molecule and experimental conditions remain unchanged. We therefore collected tens of pulling and relaxation cycles for each tether to compare the resulting FTC ensembles and unfolding and folding force distributions across ionic conditions.

### 3.2 K^+^ Enhances Stability of a G:U-Rich RNA Hairpin Over Na^+^

Figure 2A overlays representative FTCs from one analyzed molecule per ionic condition, whereas Fig. 2B summarizes the unfolding and folding forces across the analyzed molecules and cycles. The force-extension curves corresponding to the FTCs in Fig. 2A are shown in Fig. S1. In 100 mM KCl, the hairpin unfolded at 12.7 ± 0.4 pN and folded at 7.4 ± 0.3 pN (mean ± SEM; *N* = 7 molecules, 214 cycles) whereas in 100 mM NaCl, it unfolded at 12.2 ± 0.3 pN and folded at 6.5 ± 0.3 pN (*N* = 13 molecules, 231 cycles). Thus, at the applied pulling speed, the unfolding- and folding-force distributions were shifted by approximately 0.5 pN and 0.8 pN, respectively toward higher force in KCl, suggesting a greater mechanical stability. The continuous portions of the FTCs overlapped closely between the two monovalent-salt conditions (Fig. 2A), indicating similar overall elastic responses over the measured force range. For each molecule, the folded and unfolded branches were fitted using a composite elastic model containing the traps and worm-like-chain (WLC) terms for the DNA handles, DNA-RNA hybrid, and unfolded ssRNA, together with a rigid-segment description of the folded hairpin (Fig. 2A, *red dashed*) (27, 33, 34). The elastic response of all tethers was quantitatively captured the composite model (*red*) with common persistence lengths and with the hairpin fully folded in the folded branch and fully unfolded in the unfolded branch. The ion-dependent shift in unfolding force was therefore not accompanied by an evident change in the elastic response of the tether.

Because transition forces are kinetic observables that depend on the pulling rate and tether compliance, they do not directly provide the equilibrium stability of the hairpin. We therefore used the nonequilibrium work measurements to determine the equilibrium free energy of unfolding at zero force. For each cycle, we integrated force with respect to trap separation between common endpoints along the forward branch to obtain the unfolding work, and along the reverse branch to obtain the sign-mirrored folding work. After subtracting the fitted elastic stretching contribution, *W*_stretch_, the corrected forward and mirrored-reverse work values were pooled by condition and displayed as *P*_F_(*W* ) (*solid*) and *P*_R_(−*W* ) (*dashed*) histograms, respectively (Fig. 2C). Crooks fluctuation theorem (CFT) predicts that the two distributions intersect at Δ*G*. However, because estimates obtained directly from the binned histogram crossing depend on the binning procedure, we estimated Δ*G* from the unbinned corrected-work values using the Bennett acceptance-ratio method (BAR) (39).

This analysis yielded Δ*G* = 26.3 ± 0.3 *k*_B_*T* in 100 mM KCl and Δ*G* = 24.1 ± 0.3 *k*_B_*T* in 100 mM NaCl, where the uncertainties are bootstrap standard errors (SE). Defining ΔΔ*G ≡* Δ*G*_K_ − Δ*G*_Na_, we obtained ΔΔ*G* = 2.2 ± 0.5 *k*_B_*T* (propagated bootstrap SE). The positive value reflects a higher unfolding free energy in K^+^ than in Na^+^. Because the finite-force elastic contributions were removed, these values describe the equilibrium free-energy difference between the folded and unfolded states at room temperature in the same buffer, rather than a rupture-force value or a pathway-dependent free energy. The log ratio slopes were consistent with CFT, yielding 0.9 ± 0.2 for K^+^ and 0.9 ± 0.2 for Na^+^ (bootstrap SEs), compared with the predicted slope of one (Fig. 2D).

Previous optical-tweezers measurements found two TAR-derived RNA hairpins to be 4–6 *k*_B_*T* more stable in NaCl than in KCl at concentrations ranging 100 mM - 1 M salt (27). Simulations of TAR subsequently attributed this sodium preference to differences in the association modes of Na^+^ and K^+^ and the resulting efficiency of phosphate charge screening (29). Interestingly, against this background, the MALAT1-like hairpin showed the opposite ion dependence.

### 3.3 Replacing G:U with G:C Pairs Reverses the Monovalent-Ion Preference

To test whether the preference for K^+^ depended on the G:U-rich sequence, we prepared a control construct in which all six G:U wobble pairs were replaced with canonical G:C pairs. This G:U-free construct retained the overall stem–loop architecture and DNA-handle configuration, allowing the effect of these substitutions to be examined in otherwise matched pulling experiments. We pulled the G:U-free hairpin under the same 100 mM KCl and NaCl conditions used for the G:U-rich construct.

Replacing the G:U pairs with G:C pairs markedly increased the unfolding force in both salts but reversed its ion dependence. In 100 mM KCl, the G:U-free hairpin unfolded at 19.0 ± 0.1 pN and folded at 11.5 ± 0.2 pN (mean ± SEM; *N* = 17 molecules, 199 cycles) whereas in in 100 mM NaCl, it unfolded at 19.3 ± 0.3 pN and folded at 11.6 ± 0.3 pN (*N* = 14 molecules, 183 cycles). The unfolding- and folding-force distributions were therefore shifted by 0.3 pN and 0.1 pN toward higher force in NaCl, respectively, opposite to the shift observed for the G:U-rich hairpin (Fig. 2B). The equilibrium free-energy measurements showed the same reversal. For the G:U-free hairpin, CFT analysis yielded Δ*G* = 61.3 ± 0.3 *k*_B_*T* in 100 mM KCl and Δ*G* = 64.1 ± 0.4 *k*_B_*T* for 100 mM NaCl. The G:U-free hairpin therefore had a higher unfolding free energy in Na^+^ than in K^+^, with ΔΔ*G*_K−Na_ = −2.8 ± 0.5, *k*_B_*T* . The log ratio plot yielded a slope of 0.9 ± 0.2 for K^+^ and a slope of 0.8 ± 0.2 for Na^+^ (Fig. 2D), confirming CFT within experimental uncertainty. Together, these results show that, under the Mg^2+^-free monovalent-salt conditions tested, K^+^ preferentially stabilizes the G:U-rich MALAT1-like hairpin relative to Na^+^, whereas the G:U-free hairpin exhibits the opposite ion preference.

### 3.4 Mg^2+^ Further Stabilizes the G:U-Rich RNA Hairpin

Because Mg^2+^ is an abundant divalent cation at physiological conditions that can engage in both electrostatic screening and site-specific coordination (6, 63), we next examined the effect of Mg^2+^ ion on the stability of G:U-rich hairpin. Mg^2+^ is known to act in combination with monovalent cations, sometimes synergistically and sometimes competitively (7, 64, 65) making it important to assess whether its stabilizing influence differs in G:U rich RNAs. Addition of 2 mM Mg^2+^ to either K^+^ or Na^+^ buffer resulted in a clear increase in mean unfolding force relative to the corresponding Mg^2+^-free conditions (Figs. 2A and B). In 100 KCl + 2 mM MgCl_2_, the unfolding force increased to 14.2 ± 0.5 pN and the folding force increased to 7.9 ± 0.3 pN (mean ± SEM; *N* = 8 molecules, 166 cycles), while in 100 NaCl + 2 mM MgCl_2_ the unfolding force reached 14.8 ± 0.2 pN and the folding force reached 8.3 ± 0.2 pN (*N* = 11 molecules, 141 cycles). These results indicate that Mg^2+^ further stabilizes the G:U-rich RNA hairpin regardless of the monovalent cation present, with slightly higher stabilization observed in the Na^+^ background.

To assess the contribution of Mg^2+^ alone, we also measured unfolding in a Mg^2+^-only buffer at a concentration (35 mM) chosen to match the ionic strength of the K^+^/Na^+^ plus Mg^2+^ condition. Under this Mg^2+^-only condition, the hairpin transitioned at even higher forces, with unfolding at 17.1 ± 0.4 pN and folding at 10.2 ± 0.4 pN (*N* = 16 molecules, 198 cycles), indicating that high Mg^2+^ concentrations provide markedly stronger stabilization than either mixed-ion condition at the same ionic strength, consistent with the previously reported 1:100 rule (66, 67).

### 3.5 Simulations Reveal Atomic Details of the Unfolding Process

To investigate the molecular mechanism of ion size dependent RNA stabilization we conduct steered molecular dynamics (SMD) simulations of the MALAT1-like RNA hairpin in 100 mM Na^+^ and 100 mM K^+^ under conditions matching the monovalent-salt experiments. Representative force-extension curves and corresponding structural snapshots are shown in Figure 3. Although the absolute forces obtained from SMD are not expected to match the experimental values because the pulling rates are much higher in the simulations, the qualitative trend is the same: the RNA sustains a larger mechanical load in K^+^ than in Na^+^, consistent with the higher unfolding force measured experimentally. The apparently single cooperative unfolding event observed with optical tweezers is resolved into two sequential unfolding transitions. In both ionic environments, the first major force drop occurs at an extension of ∼13-16 nm. and corresponds to rupture of the first G:U-rich region. Structural snapshots collected before and after this transition show that unfolding is initiated by disruption of the tandem 41G-10U and 40G-11U wobble pairs (Fig. 3A right). We therefore identified this tandem G:U element as an early load-bearing motif within the hairpin.

**Figure 3.**
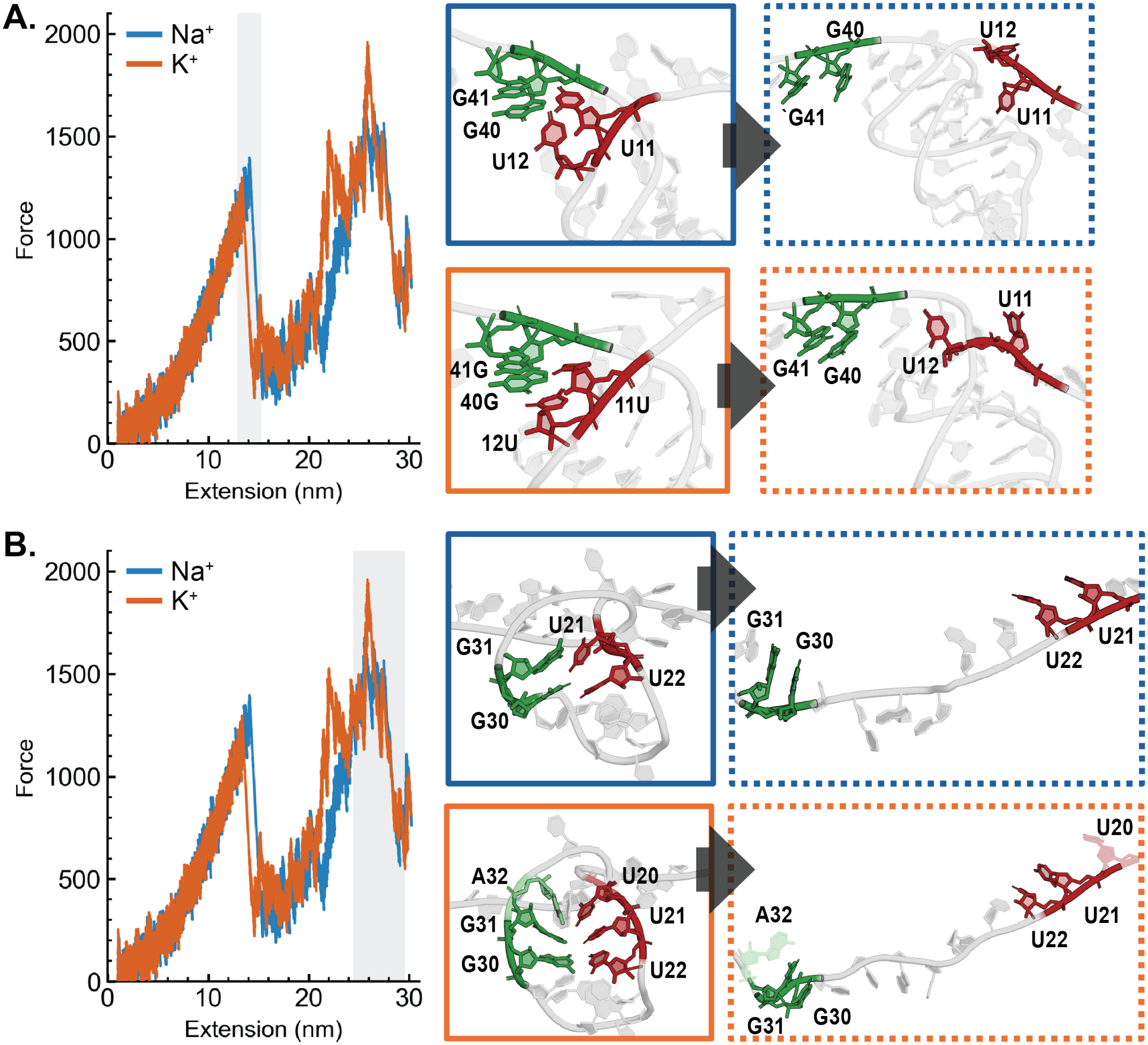
Steered molecular dynamics (SMD) simulations of mechanical unfolding of the MALAT1-like RNA hairpin. Force–extension curves and representative structures from SMD pulling simulations in 100 mM NaCl (*blue*) and 100 mM KCl (*orange*) at **(A)** the first rupture event and **(B)** the second rupture. Detailed views of the first and second rupture events are shown in Figs. S2 and S3, respectively.

A second rupture event appears at larger extension (∼25-29 nm; Fig. 3B) and is associated with the highest force maximum along the pulling coordinate, indicating that it represents the dominant mechanical barrier of the unfolding pathway. This event corresponds to disruption of the second G:U-rich core centered on G30/G31 and U21/U22. In K^+^, the pre-rupture structure additionally retains a A32/U20 contact that is absent in Na^+^, providing a plausible additional support for the larger force maximum in potassium. Thus, analysis of the pulling simulations suggest that K^+^ does not alter the overall unfolding pathway; rather, it strengthens the same mechanically resistant core that governs unfolding.

### 3.6 K^+^ Stabilizes RNA by preferential Binding to its G:U Wobble Pairs

To understand the origin of this additional stabilization that arise due to the disruption of G:U rich units, we next examined ion distributions around the folded hairpin. Residue-resolved cation densities show clear sequence specificity, with the strongest enrichment occurring near the G:U-rich segments (Fig. 4A). K^+^ displays a higher overall association with the RNA than Na^+^, and this accumulation is most pronounced at the tandem G:U motifs identified above as the principal mechanical clamps. Analysis of ion localization in the major groove further shows that K^+^ preferentially associates with guanine and uracil, whereas Na^+^ localizes predominantly near uracil and exhibits weaker sequence discrimination overall (Fig. 4B). Representative simulation snapshots reveal two recurring K^+^ binding modes in which the ion bridges neighboring G:U pairs through coordination to guanine N7 and O6 atoms, with characteristic ion-ligand distances of ∼2.8-2.9 Å (Fig.4C).

**Figure 4.**
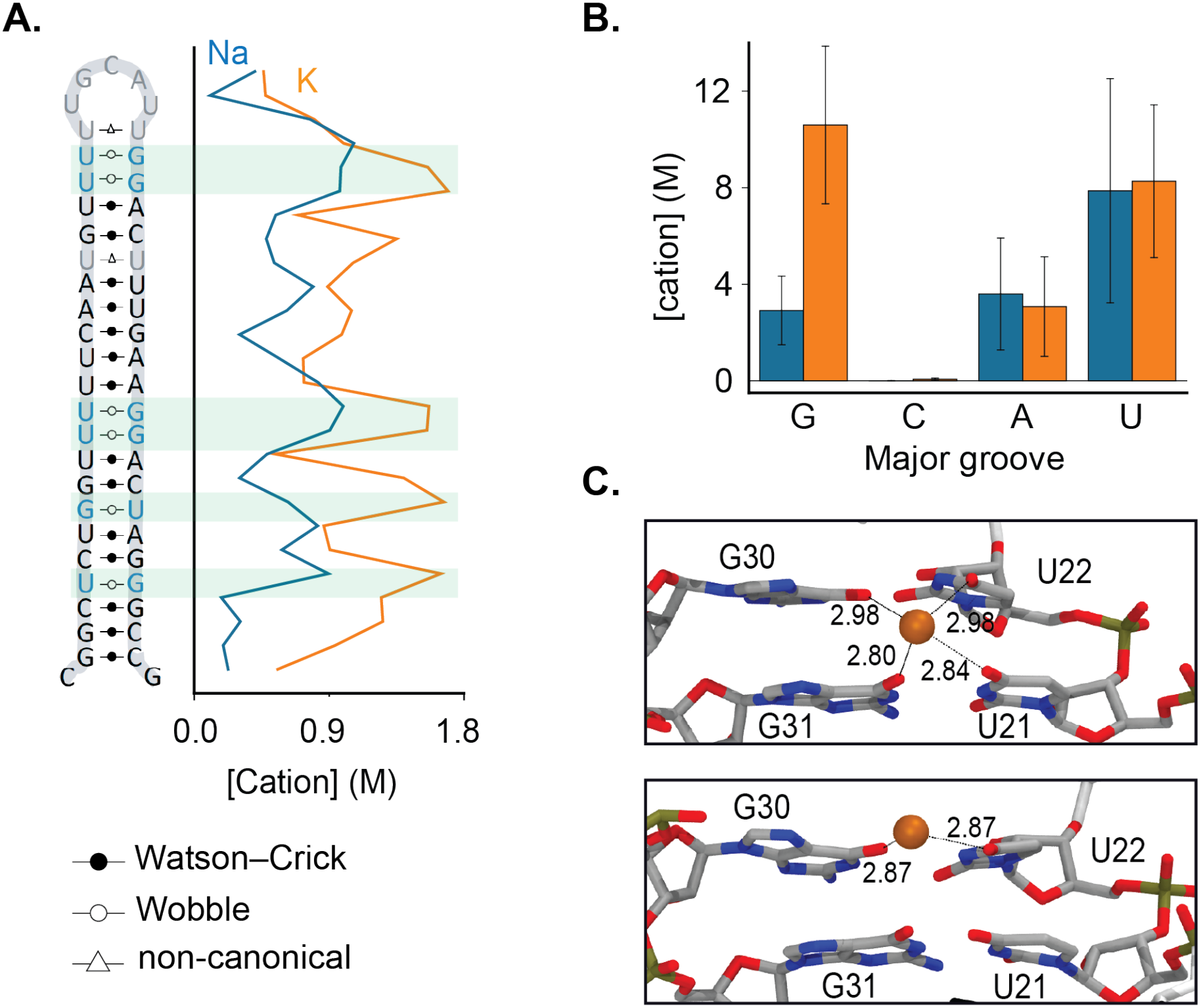
Binding of Na^+^ and K^+^ ions to RNA in pure cationic solutions. **(A)** Local concentrations of Na^+^ and K^+^ around the RNA cylindrical axis groove as a function of sequence position along the MALAT1-like RNA hairpin. The secondary-structure representation of the RNA shows G:U wobble pairs (*light blue*), canonical base pairs (*black*), and single-stranded/non-canonical (*gray*). **(B)** Residue-level average concentrations of cations within 3.5Å cutoff from RNA, comparing Na^+^ (*blue*) and K^+^ (*orange*). **(C)** Representative direct binding modes of chelated K^+^ association with stacked G:U wobble base pairs. Ionic conditions: 100 mM Na^+^ (*blue*), 100 mM K^+^ (*orange*).

Together, these results provide a structural explanation for the optical tweezers measurements: tandem G:U pairs act as local electrostatic pockets, and K^+^ preferentially stabilizes these motifs through forming chelated ion clamps. This mechanistic picture also helps to interpret the sequence-dependence established by the G:U-free control construct described above, where replacement of the G:U wobble pairs by G:C pairs restores the conventional Na^+^ *>* K^+^ stabilization trend.

### 3.7 Mixed-ion simulations explain Mg^2+^-enhanced stabilization and competition with monovalent ions

To rationalize the stability trends observed in the Mg^2+^-containing buffers, we performed a new set of equilibrium molecular dynamics simulations of the folded MALAT1-like RNA hairpin under ionic conditions matching the experiments. These calculations were designed to explain why addition of Mg^2+^ increases the unfolding force in both monovalent backgrounds, why the effect is stronger in the Na^+^/Mg^2+^ mixture than in the K^+^/Mg^2+^ mixture, and why the Mg^2+^-only condition yields the highest stability overall.

For that purpose, we first compute the preferential partition coefficient, expressed as the excess positive charge accumulated around the RNA, and from this value, we estimated the fraction of RNA negative charge neutralized by counterion condensation in each case (Fig. 5A). Despite the similar ionic strengths of these solutions, the extent of electrostatic screening differed substantially. In the pure monovalent conditions, the RNA exhibited approximately 75% charge compensation, in good agreement with Manning’s ideal-rod description of RNA (68). Presence of Mg^2+^ markedly increased this screening, with the compensated charge rising to about 85% in the mixed-ion solutions and increased further in the Mg^2+^-only system to about 92%. This trend closely mirrors the optical tweezers measurements where Mg^2+^ increased the unfolding force in both monovalent backgrounds and even more in the pure Mg^2+^ system.

**Figure 5.**
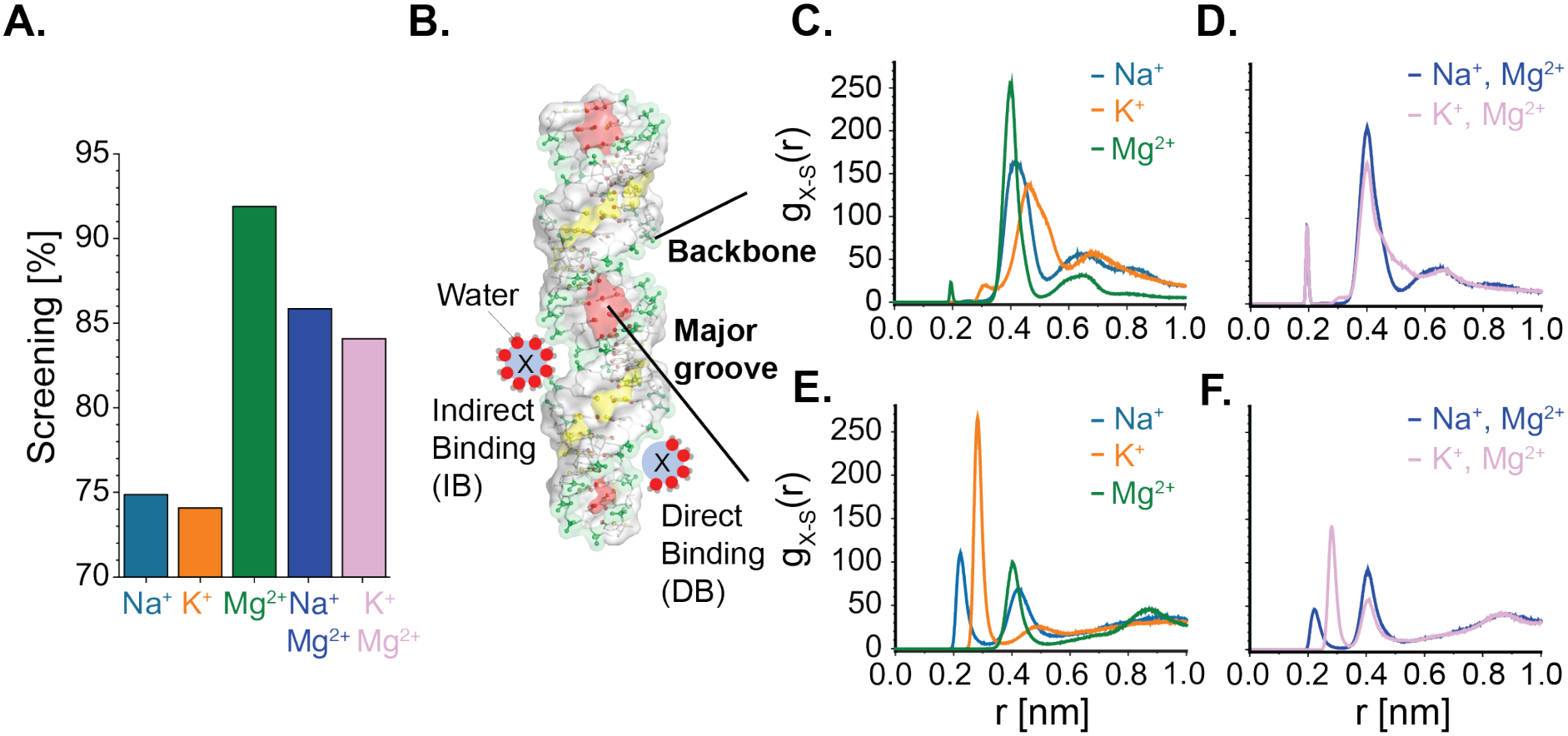
Cation distributions around the MALAT-like RNA hairpin in pure and mixed ionic solutions. **(A)** Screening of RNA charges based on excess ion accumulation. **(B)** Three dimensional representation of the RNA structure showing phosphate groups on the backbone (*light green*) and the major groove (*light red*). Direct and indirect binding modalities are illustrated for a cation (*X* ) together with its hydration water molecules (*red*). Plots on the right show radial distribution functions (RDFs) of for the monovalent ions around the (**C**,**D**) phosphate backbone and (**E**,**F**) major groove. Results are shown separately for (**C**,**E**) pure and (**D**,**F**) mixed ion conditions for clarity. First peaks correspond to the direct binding, second peaks correspond to indirect binding of ions to the RNA. Corresponding RDFs around the minor groove are shown in Fig. S4. Ionic conditions: 100 mM Na^+^ (*blue*), 100 mM K^+^ (*orange*), 100 mM Na^+^ and 2 mM Mg^2+^ (*deep blue*), 100 mM K^+^ and 2 mM Mg^2+^ (*pink*), 35 mM Mg^2+^ (*green*).

To understand why the Na^+^/Mg^2+^ mixture stabilizes the hairpin more than the K^+^/Mg^2+^ mixture, we next analyzed ion distributions around two classes of RNA interaction sites: phosphate-backbone atoms and major-groove atoms (Fig. 5B). Radial distribution functions of pure and mixed ionic conditions are shown in Figs. 5C and D, respectively. We observe that, in the pure monovalent systems, Na^+^ associates slightly more strongly than K^+^ with the phosphate backbone, whereas K^+^ shows a markedly stronger enrichment in the major groove. This behavior is consistent with our earlier analysis showing preferential K^+^ localization near G and U residues (Fig. 3). In the pure Mg^2+^ system, Mg^2+^ accumulates strongly at the phosphate backbone because of its higher charge, while also populates at the major groove, the primary localization region for K^+^.

The RDF of the mixed-ion systems reveal the origin of the distinct responses observed experimentally and in the screening ratios shown in Fig. 3A. Mixtures show weaker binding compared to pure Mg^2+^ due to ion competition. Both monovalents and the divalent condense around the phosphate backbone. Presence of monovalents around the backbone reduced the more efficient Mg^2+^ binding, leading to lower screening. Between the two mixtures, the Na^+^/Mg^2+^ mixture shows competition between Na^+^ and Mg^2+^ primarily at the phosphate backbone, leaving the major groove more accessible to Mg^2+^. In contrast, in the K^+^/Mg^2+^ mixture, K^+^ competes with Mg^2+^ at both the phosphate backbone and the major groove. This broader competition weakens the overall Mg^2+^ cation association at the two principal RNA binding regions, thereby reducing screening efficiency further relative to the Na^+^/Mg^2+^ condition. Together, these results indicate that Mg^2+^ enhances mechanical stability primarily through increased charge neutralization. This effect is know to arise due to lower entropic penalty paid by divalent cations. The subtle difference between Na^+^/Mg^2+^ and K^+^/Mg^2+^ arises from how the monovalent ions partition between backbone and major-groove sites and therefore ion competition determines the stability.

## 4 DISCUSSION

We discovered a sequence-specific monovalent-ion dependent RNA satbilization for G-U-rich RNA hairpin. The RNA show specific ion binding preference to potassium (K^+^) stabilizing the RNA hairpin more effectively than sodium (Na^+^). Replacing all six G:U wobble pairs with G:C pairs reversed the ion preference, with Na^+^ providing greater stabilization of the G:U-free hairpin (Fig. 2C). The preference for K^+^ in the G:U-rich hairpin is surprising given the conventional expectation that Na^+^, with its higher charge density,(29, 69) should confer greater stability. However, prior studies (29, 70) have shown that K^+^ preferentially binds within RNA’s major groove, whereas Na^+^ more often associates with phosphate backbones, leading to different stabilization outcomes depending on RNA geometry(29). This preference for major-groove binding may help explain the greater mechanical resistance of our hairpin in K^+^, as G:U wobble pairs create favorable electrostatic environments for cation coordination(23).

Bulk optical-melting measurements have shown that adding Mg^2+^ to Na^+^-containing solutions stabilizes RNA duplexes with tandem G:U wobble pairs (71). More recently, Ghosh *et al*. derived nearest-neighbor parameters from melting curves of RNA duplexes under crowding and found greater stability of Watson–Crick duplexes in Na^+^ than in K^+^ (72). However, neither study directly compared the impact of K^+^ and Na^+^ on the stability of G:U-rich RNAs. Here, optical tweezers resolved individual unfolding and refolding transitions at fixed temperature, allowing us to compare transition-force and work distributions between ionic conditions. CFT analysis of these nonequilibrium work distributions, with elastic corrections, yielded equilibrium unfolding free energies at zero force (36, 73). These were 26.3 ± 0.3, *k*_B_*T* in K^+^ and 24.1 ± 0.3, *k*_B_*T* in Na^+^, corresponding to approximately 2.2, *k*_B_*T* greater stability in K^+^ (Fig. 2C). For comparison, Martinez-Monge *et al*. estimated an average Mg^2+^-specific stabilization of 6 ± 2, *k*_B_*T* per ion in an *E. coli* 16S rRNA three-way junction, assuming three bound Mg^2+^ ions (11). The preference for K^+^ raises the question of whether G:U pairs provide local coordination environments that favor K^+^ over Na^+^.

Crystallographic studies have identified monovalent cations at G:U major-groove sites, many of which were modeled as Na^+^. However, this apparent predominance does not establish a physiological preference for Na^+^. It partly reflects the common use of Na^+^-containing crystallization buffers and the difficulty of collecting the anomalous-diffraction data needed for unambiguous K^+^ assignment (10, 12, 64). Notably, there is precedent from guanine-quartet assemblies, where K^+^ has been shown to stabilize G-quadruplex structures much more effectively than Na^+^ (74, 75). This preference is attributed to K^+^’s optimal ionic radius and coordination geometry, which allow it to fit snugly within the central channel of stacked G-quartets, whereas Na^+^ is less compatible. In our simulations, K^+^ accumulated near G:U wobble pairs, while Na^+^ exhibited noticeably weaker sequence dependence (Fig. 4A). Furthermore, K^+^ was enriched near guanine (Fig. 4B) and frequently adopted two recurring coordination modes at the G:U major groove (Fig. 4C). These observations suggest that favorable K^+^ coordination at G:U pairs may contribute to hairpin stabilization, analogous to the role of coordination geometry in G-quadruplexes.

Our experiments demonstrate that Mg^2+^ increases mechanical stability in both mixed K^+^/Mg^2+^ and Na^+^/Mg^2+^ buffers relative to the corresponding monovalent-only conditions. The greatest stabilization was observed in the Mg^2+^-only buffer (Fig. 2B). These findings are consistent with the stabilizing effects of Mg^2+^ on RNA secondary structure (71, 76). They also fit within the broader literature on Mg^2+^-dependent RNA folding, including studies of tertiary-structure stabilization in tRNA through site-specific coordination, including inner-sphere binding and diffuse charge screening(76–78). The relative contributions of these mechanisms depend on the local electrostatics (12, 64), providing a framework for interpreting the enhanced ion occupancy observed in our simulations. Two-dimensional infrared (2D-IR) spectroscopy and simulations have also shown that Mg^2+^ contact pairs with backbone phosphates stabilize tertiary structure of tRNA(79). However, the differences between our mixed-ion and Mg^2+^-only results argue for considering intracellular ion composition when assessing the implications for RNA folding and function.

Potassium predominates over sodium in both the cytosol and nucleoplasm (80, 81), where RNAs undergo processing, translation, and turnover (82). G:U wobble pairs together contribute to RNA architecture and molecular recognition across diverse functional RNA classes (20, 21). Notably in the lysine riboswitch, K^+^ bridging the lysine and a conserved G:U pair is essential for function. Replacing K^+^ with Na^+^ reduces lysine affinity by more than 30-fold, while G-to-A substitution alters ligand recognition and eliminates K^+^-dependent enhancement of transcription termination (83, 84). For the MALAT1-like hairpin studied here, the remaining question is whether the cation-dependent conformational shifts alter hnRNPC binding to the corresponding hairpin in native MALAT1 (61, 62). Any resulting changes in binding would also need to be examined for their consequences for pre-mRNA splicing. Together, the riboswitch findings and our single-molecule experiments and MD simulations suggest that some G:U-containing motifs may act as ion-sensitive structural elements through which ionic composition influences RNA folding and molecular recognition.

## 5 CONCLUSION

In conclusion, our single-molecule measurements and molecular simulations show that RNA stabilization depends on ion identity and local sequence context. K^+^ stabilizes the G:U-rich hairpin studied here more effectively than Na^+^ under monovalent-only conditions, and adding Mg^2+^ to either buffer further increases its stability. The simulations suggest that local ion coordination at G:U tandems contribute to these effects alongside electrostatic screening. These findings emphasize the need to account for physiologically relevant ionic conditions and local sequence context when studying RNA folding, with implications for future investigations of RNA function and therapeutic targeting.

## 6 ACKNOWLEDGEMENTS

This research was carried out on the High Performance Computing resources at New York University Abu Dhabi and supported by AD181 faculty research grant to SK and by AD416 faculty research grant to AAR. We thank Pascal Auffinger for useful insights and helpful discussions.

## Conflict of interest statement

Authors declare no competing interests.

## Data availability statement

Data and codes for MD simulations are available on request. Optical tweezers pulling data for wild type and G:U-free mutant MALAT1-like hairpin in the presence of 100 mM KCl or 100 mM NaCl are available at doi:10.5281/zenodo.23123289.

## Notes

### Competing Interest Statement

The authors have declared no competing interest.

