## Supplemental Figures for "Potassium binding at G:U motifs modulates RNA hairpin stability"

[*]Correspondence: a.rebane@nyu.edu or serdal@nyu.edu.


### 1 Single-molecule optical tweezers experiments

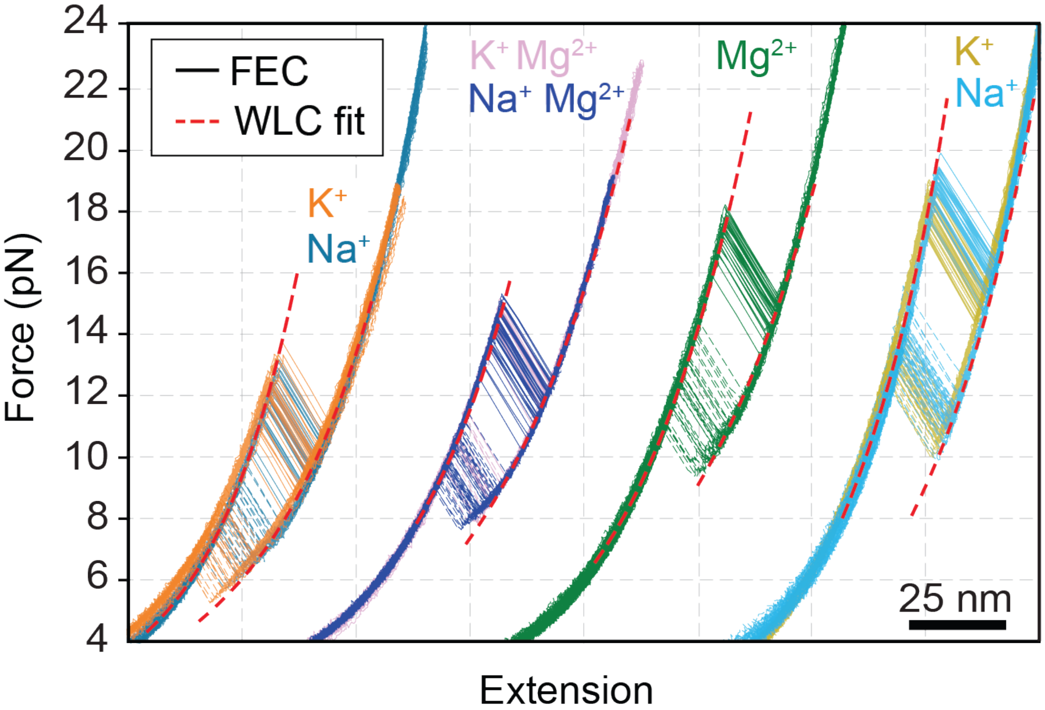


**Figure S1:** Force-extension curves (FECs) corresponding to the FTCs shown in Fig. 2A. Solid and dashed lines correspond to stretching and relaxing branch of the FEC. Ionic conditions: 100 mM $Na^+$ (*blue*), 100 mM $K^+$ (*orange*), 100 mM $Na^+$ and 2 mM $Mg^{2+}$ (*deep blue*), 100 mM $K^+$ and 2 mM $Mg^{2+}$ (*pink*), 35 mM $Mg^{2+}$ (*green*), G:U-free hairpin in 100 mM $K^+$ (*hazel*) and G:U-free hairpin in 100 mM $Na^+$ (*light blue*).

| Construct | $[Na^+]$ (mM) | $[K^+]$ (mM) | $[Mg^{2+}]$ (mM) | Molecules | Total cycles |
| --- | --- | --- | --- | --- | --- |
| **WT** | 0 | 100 | 0 | 7 | 214 |
| **WT** | 100 | 0 | 0 | 13 | 231 |
| **G:C** | 0 | 100 | 0 | 17 | 199 |
| **G:C** | 100 | 0 | 0 | 14 | 183 |
| **WT** | 0 | 0 | 35 | 16 | 198 |
| **WT** | 100 | 0 | 2 | 11 | 141 |
| **WT** | 0 | 100 | 2 | 8 | 166 |

**Table S1:** Number of molecules and total number of cycles pulled at each condition. Constructs are abbreviated by **WT** for MALAT1-like, and **G:C** for G:U-free hairpin.

### 2 Detailed view of the steered MD simulations of the RNA

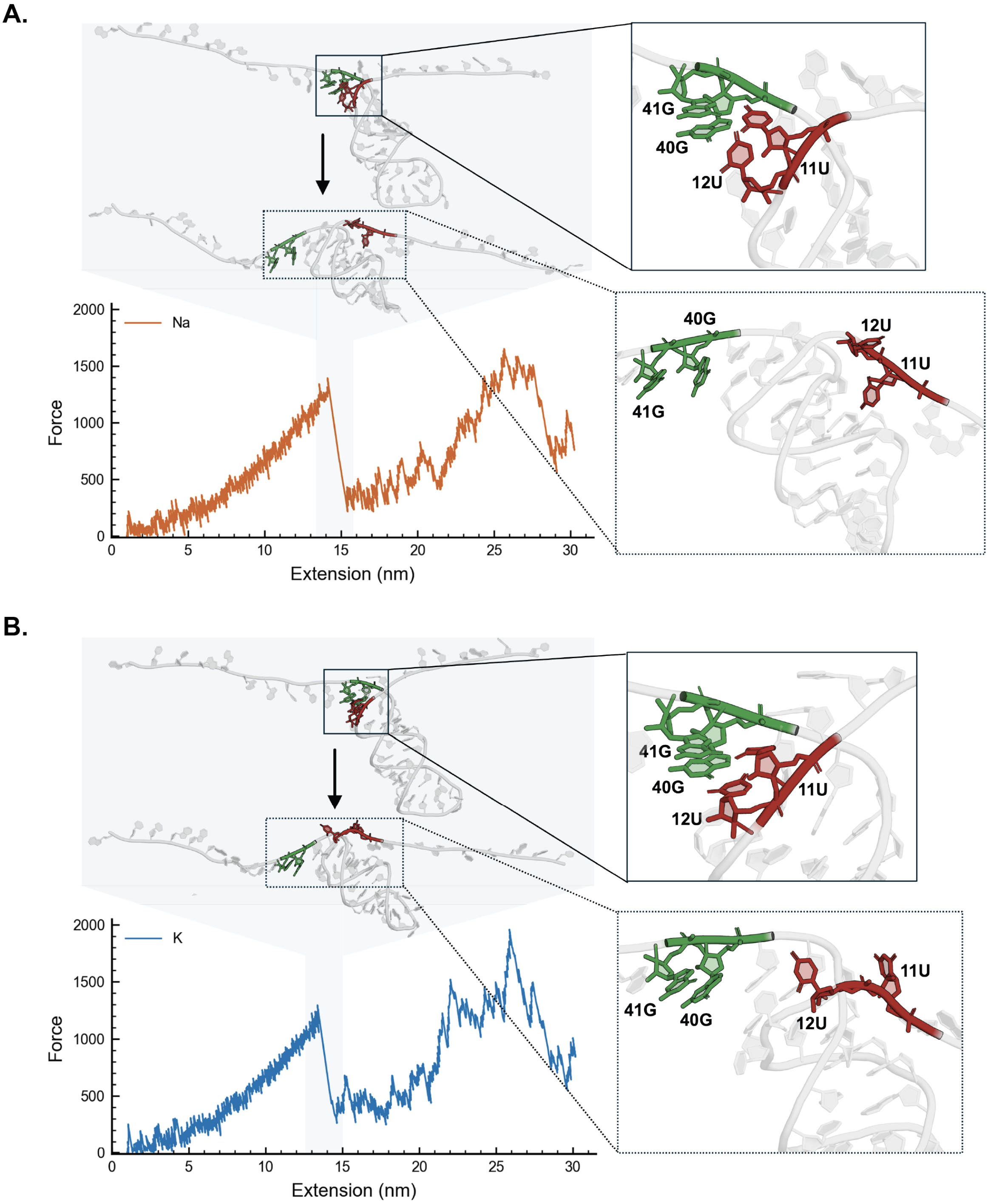


**Figure S2:** First rupture event shown in Fig. 3A: force–extension curves and representative structures from SMD pulling simulations in **(A)** $Na^+$ and **(B)** $K^+$.

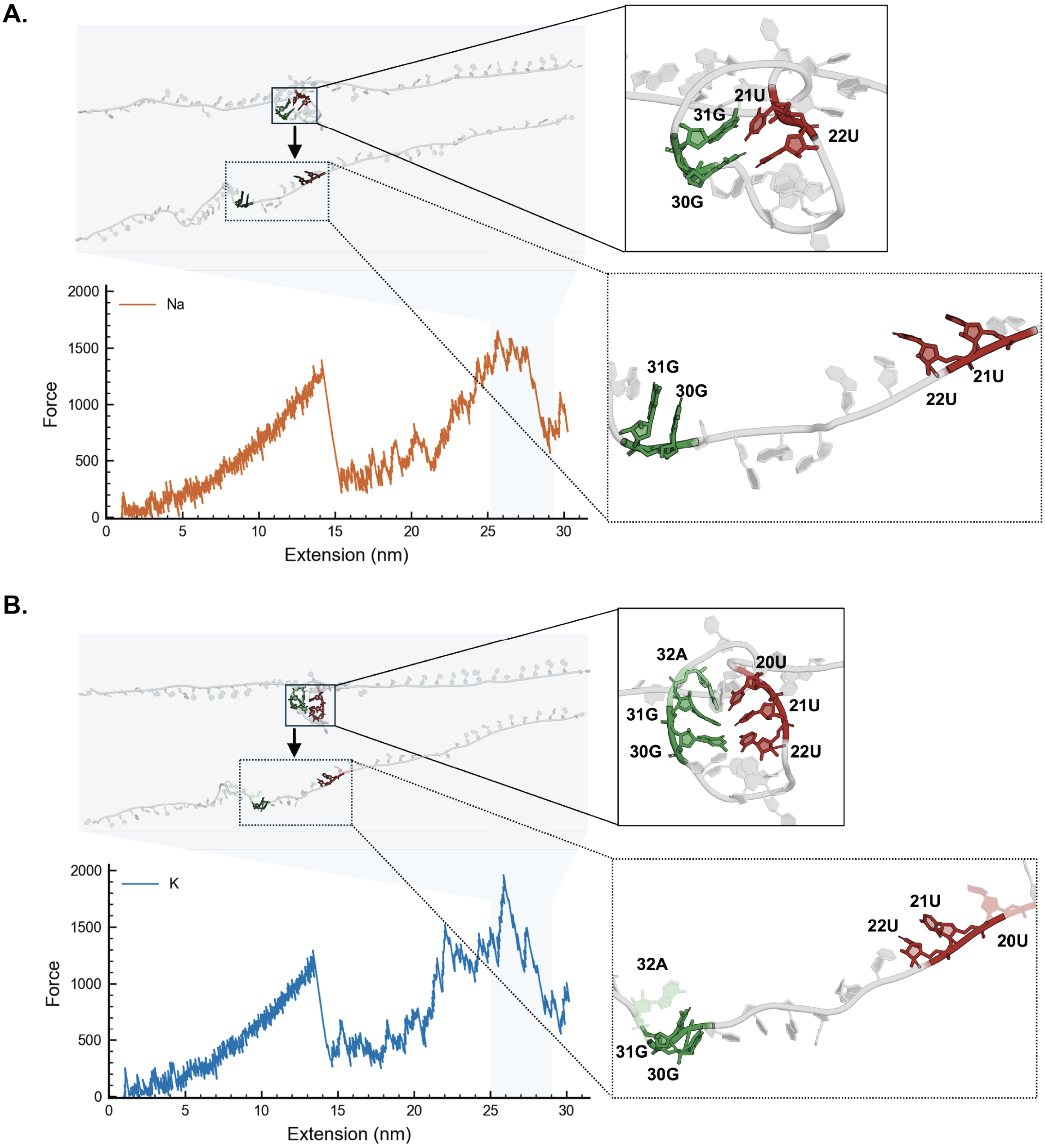


**Figure S3:** Second rupture event shown in Fig. 3B: force–extension curves and representative structures from SMD pulling simulations in **(A)** $Na^+$ and **(B)** $K^+$, focusing on the second major rupture event at larger extension.

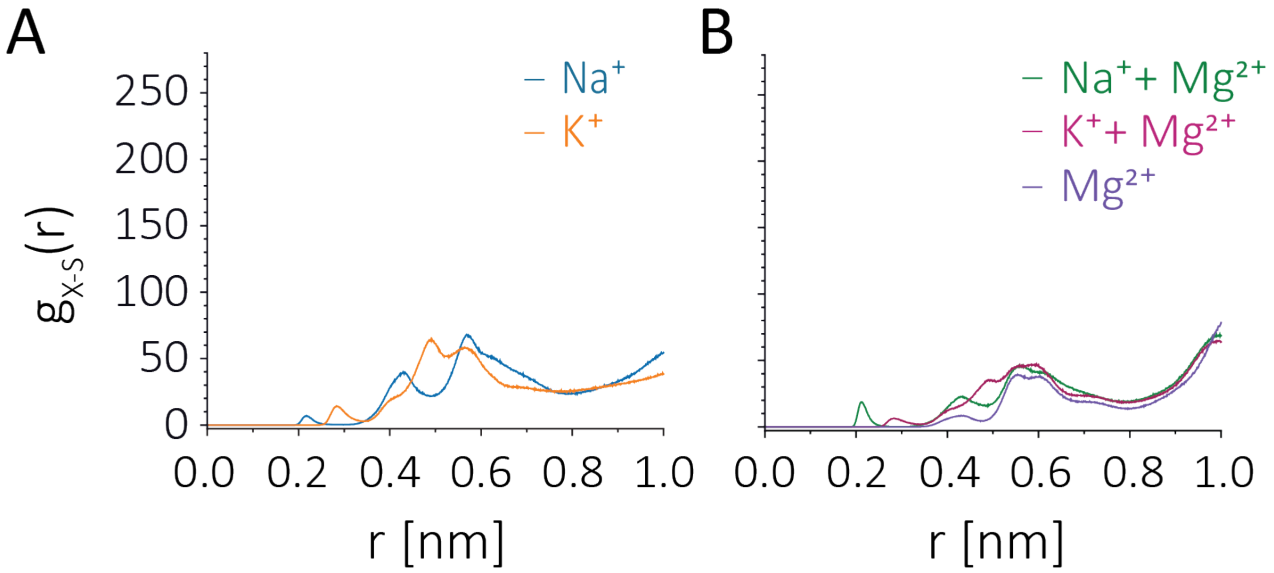


**Figure S4:** RDFs of monovalent ions with respect to the RNA minor groove atoms (highlighted in yellow in Fig. 5B). Results are shown for **(A)**, $Mg^{2+}$-free solutions, and **(B)**, $Mg^{2+}$-containing solutions.
